# Converging evidence for odorant-binding protein-mediated insecticide sequestration in the Colorado potato beetle, *Leptinotarsa decemlineata*

**DOI:** 10.64898/2026.12.27.777010

**Authors:** James A. Abendroth, Timothy W. Moural, Srisha Bista, Alexis Au, Autumn Heltman, Donald C. Weber, Andrei Alyokhin, Fang Zhu

**Affiliations:** Department of Entomology, Pennsylvania State University, University Park, PA 16802, USA; Department of Physics, Pennsylvania State University, University Park, PA 16802, USA; Invasive Insect Biocontrol and Behavior Laboratory, USDA Agricultural Research Service, BARC–West, Beltsville, MD 20705, USA; School of Biology and Ecology, University of Maine, Orono, ME 04469, USA; Huck Institutes of the Life Sciences, Pennsylvania State University, University Park, PA 16802, USA

**Keywords:** Odorant-binding protein . Crystal structure . Sequestration . Insecticide Resistance

## Abstract

The rapid evolution of insecticide resistance in insect pests threatens agricultural sustainability and underscores the need to better understand both established and emerging resistance mechanisms. Although odorant-binding proteins (OBPs) have traditionally been associated with chemoreception, accumulating evidence suggests that they may also contribute to insecticide resistance. Here, we integrated biochemical, structural, and functional approaches to investigate the role of LdecOBP36 in insecticide susceptibility in the Colorado potato beetle (CPB), *Leptinotarsa decemlineata*. *LdecOBP36* was predominantly expressed in adult antennae of both sexes, with approximately threefold higher expression in an insecticide-resistant strain than in a susceptible strain. Competitive fluorescence displacement assays revealed preferential binding of LdecOBP36 to several organophosphate and pyrethroid insecticides, with limited affinity for most plant volatiles examined. The crystal structure of LdecOBP36, determined at 1.06 Å resolution, revealed a central hydrophobic cavity of 784.3 Å³. Molecular docking further suggested that structurally diverse ligands occupy partially overlapping regions of this cavity. RNA interference-mediated silencing of *LdecOBP36* increased adult CPB susceptibility to chlorpyrifos and permethrin but had no detectable effect on imidacloprid susceptibility. Taken together, our results support a model in which LdecOBP36 contributes to insecticide resistance by binding and sequestering hydrophobic insecticides, potentially reducing their bioavailability at neuronal target sites. Our findings highlight an underappreciated role of OBPs in modulating insecticide efficacy and provide new insights into nonclassical mechanisms of insecticide resistance in this agriculturally important pest.

## Introduction

Insects have evolved highly sensitive olfactory systems that are critical to their unique life histories (Brandt and Huppert 2025; Dethier 1947; Hansson and Stensmyr 2011). Detection of airborne molecules by the antennae enables the localization of potential hosts, mates, and predators, all of which are vital for survival and reproductive success (Leal 2013; Schneider 1964; Steinbrecht 1997). In some systems, behavioral and physiological responses can be triggered by minute concentrations of chemical cues reaching an individual sensillum, even when emitted by sources located kilometers away (Baker 1989; Kennedy 1977; Priesner et al. 1986). Although such sensitivity facilitates efficient detection of ecologically relevant cues, it may also increase vulnerability to excessive or toxic compounds that may interfere with olfactory signaling (Abendroth et al. 2023; Durand et al. 2010). Within the sensillar lymph, odorant binding proteins (OBPs) play critical roles in mediating this balance by solubilizing hydrophobic odorants, facilitating their transport, and potentially regulating their access to olfactory receptors (Leal 2013; Pelosi and Maida 1995; Rihani et al. 2021; Sun et al. 2018). Specifically, OBPs are typically recognized for their roles in transporting a wide range of volatile molecules, including host-derived odorants, pheromones, and other airborne chemicals, facilitating olfactory perception in insects (Abendroth et al. 2023; Jia et al. 2025; Yi et al. 2024). Moreover, recent evidence suggests that OBPs may also contribute to pesticide resistance, potentially through direct binding of pesticide compounds or by modulating pathways associated with detoxification (Abendroth et al. 2025; Pelosi et al. 2018; Pu and Chung 2024; Yang et al. 2025).

Research on pesticide resistance in insect pests has traditionally focused on target-site insensitivity and on enhanced metabolic detoxification and elimination, with the latter primarily mediated by carboxylesterases, cytochrome P450 monooxygenases, glutathione-S-transferases, UDP-glycosyltransferases, as well as ATP-binding cassette transporters (Adesanya et al. 2021; Chen et al. 2026; Cruse et al. 2023; Dermauw and Van Leeuwen 2014; Koirala et al. 2022; Scott 2026). In addition, several other mechanisms have been shown to contribute to pesticide resistance including reduced cuticular penetration, behavioral avoidance, microbiome-mediated detoxification, and more recently, the sequestration of hydrophobic xenobiotics by chemosensory and olfactory-binding proteins (Adesanya et al. 2019; Balabanidou et al. 2018; Hubbard and Murillo 2024; Ingham et al. 2020; Liu et al. 2023; Pu and Chung 2024). Given that OBPs constitute a large and rapidly evolving gene family, their potential roles in sequestration-mediated pesticide resistance warrant further investigation (Kulmuni et al. 2013; Matsuo 2008).

Over the past decade, accumulating evidence has implicated OBPs in pesticide resistance, potentially through sequestration. These studies have provided four main lines of evidence: i) elevated expression in pesticide resistant populations; ii) induction of OBP expression following pesticide exposure; iii) increased pesticide susceptibility following OBP knockdown or knockout; and iv) *in vitro* binding affinity of recombinant OBPs to pesticides (Huang et al. 2025; Li et al. 2025; Mao et al. 2025; Wu et al. 2024; Yao et al. 2024). For example, in the tobacco cutworm, *Spodoptera litura*, *OBP3* expression was induced by insecticide exposure, and the recombinant OBP3 exhibited higher binding affinities to fipronil and indoxacarb than pyrethroids (Deng et al. 2025a). Silencing of *OBP3* increased susceptibility to these pesticides by at least 20%, supporting its role in pesticide interactions. Similarly, in the Asian citrus psyllid, *Diaphorina citri*, *OBP2* was induced by imidacloprid and its silencing increased susceptibility in adult psyllids (Liu et al. 2020). Its high binding affinity to neonicotinoids further suggests a role in sequestration of these compounds (Liu et al. 2020). In the brown planthopper, *Nilapavarta lugens*, *OBP5* is constitutively overexpressed in a chlorpyrifos resistant strain and its silencing restored susceptibility (Deng et al. 2025b). Binding assays demonstrated strong binding affinity for chlorpyrifos and its active metabolites, further implicating its role in chlorpyrifos resistance (Deng et al. 2025b). Despite these findings, the mechanism by which OBPs mediate interactions with pesticides remain poorly understood and requires further investigation across insect taxa (Abendroth et al. 2023).

The Colorado potato beetle (CPB), *Leptinotarsa decemlineata* (Say), provides an excellent model system for investigating the potential roles of insect OBPs in insecticide resistance. CPB has rapidly evolved resistance to about 60 different active ingredients spanning all major insecticide classes (Mota-Sanchez 2026). Studies of its rapid adaptation to insecticides have identified several resistance mechanisms underlying insecticide resistance, including enhanced metabolic detoxification (Alyokhin et al. 2008; Pélissié et al. 2022; Zhu et al. 2016; Zhu et al. 2011). The agricultural importance of CPB as a major defoliator of potato, together with its relatively recent host range expansion from wild solanaceous plants to cultivated potato, has stimulated extensive research on its chemosensory system, particularly the role of olfaction in host selection (Alyokhin et al. 2022; Cohen et al. 2024; Jolivet et al. 2012; Schoville et al. 2018; Visser 1986). Our recent study demonstrated that an antenna-specific OBP, *LdecOBP33*, contributes to both host plant localization and imidacloprid resistance in CPB (Abendroth et al. 2025). However, the roles of other OBPs in insecticide resistance, as well as the structural basis and molecular mechanisms underlying their interactions with insecticides remain largely unexplored.

To address this knowledge gap, we structurally and functionally characterized *LdecOBP36*, an antenna-specific OBP highly expressed in both male and female adult CPBs. Specifically, we investigated its potential roles in the recognition of host plant compounds and pesticides. Using a fluorescence based competitive ligand-binding assay, we quantified the apparent binding affinity of LdecOBP36 for a range of plant volatiles, allelochemicals, and synthetic pesticides. We further determined the three-dimensional structure of LdecOBP36 by X-ray crystallography and employed molecular docking to investigate the molecular interactions between selected ligands and amino acid residues lining its binding cavity. Additionally, we used RNA interference (RNAi) coupled with insecticide bioassay to assess the contribution of *LdecOBP36* to insecticide susceptibility in adult CPBs. Building on our previous findings, this study integrates biochemical, structural, and functional approaches to elucidate the molecular basis of OBP-mediated insecticide sequestration and the potential contribution of *LdecOBP36* to insecticide resistance.

## Materials and methods

### Insect populations

Two distinct populations of CPB were used for this study. Susceptible beetles were obtained from French Agricultural Research (Lamberton, MN, USA), which were reared under laboratory conditions with no exposure to pesticides since 2003 (Liu et al. 2021; Moural et al. 2025). The resistant beetles were collected from the Aroostook Research Farm (Presque Isle, ME, USA), which exhibited resistance to multiple insecticides (Chen et al. 2014). Both populations were maintained on potato plants in butterfly habitat cages (Restcloud, Guangzhou, China) in a greenhouse at Penn State under controlled conditions of 25 ± 1 °C and a 16:8 L/D photoperiod. Eggs were collected immediately after oviposition and maintained in a controlled-environment room under similar temperature and light conditions until larvae developed to the 2^nd^ instar, when they were transferred to fresh plants in the greenhouse. Upon emergence, males and females were identified and then separated into different butterfly habitat cages until use in experiments.

### Bioinformatics analysis and phylogenetic tree construction

Based on a prior transcriptomic study performed in our lab, we identified *LdecOBP36* which exhibited 100% sequence similarity to XM_023168519.2 (Liu et al. 2021; Schoville et al. 2018). The signal peptide, isoelectric point (pI) and molecular weight (mW) were predicted using SignalP 6.0 (https://services.healthtech.dtu.dk/services/SignalP-6.0/) and ExPASy proteomic tools (https://web.expasy.org/compute_pi/) (Accessed on 12 December 2026). Throughout this study, amino acid residues were numbered according to the mature LdecOBP36 sequence, with the first residue following the predicted signal peptide designated as residue 1. A total of 35 insect OBPs previously reported to exhibit affinity for synthetic pesticides were selected for phylogenetic analysis, representing three insect orders: Coleoptera, Lepidoptera, and Hymenoptera (Table S1). Multiple sequence alignment was performed using MUSCLE in MEGA 11 (v11.0.13). A phylogenetic tree was constructed using the maximum likelihood method under the LG + G + I model with 1000 bootstrap replicates (Abendroth et al. 2023).

### RNA isolation, cDNA synthesis, and qRT-PCR

For tissue-specific gene expression analysis, antennae, heads without antennae, heads with antennae, legs, midguts, fat bodies, and reproductive organs were dissected from 1-week-old male and female adults in 1× phosphate-buffered saline (PBS) under a stereomicroscope. Tissues from males and females were collected separately for total RNA extraction. For comparison of gene expression between insecticide-susceptible and insecticide-resistant strains, total RNA was extracted from five 1-week-old adult females per strain. All samples were homogenized in TRIzol reagent (Thermo Fisher Scientific, Waltham, MA, USA), and the total RNA was extracted according to the manufacturer’s instructions. Residual genomic DNA was removed using Invitrogen Turbo^TM^ DNAse (Thermo Fisher Scientific, Waltham, MA, USA). The concentration and purity of DNase-treated RNA samples were assessed using a NanoDrop One spectrophotometer (Thermo Scientific, Madison, WI, USA). Purified RNA samples were reverse-transcribed into complementary DNA (cDNA) using M-MLV reverse transcriptase (Promega, Madison, WI, USA) for subsequent quantitative real-time PCR (qRT-PCR) analyses.

qRT-PCR was conducted using a CFX96 Touch Deep Well Real-Time PCR Detection System (Bio-Rad Laboratories, Hercules, CA, USA). Each 10 µL reaction contained 1 µL of cDNA, 5 µL of Forget-Me-Not^TM^ EvaGreen qRT-PCR Master Mix (Avantor Inc., Radnor, PA, USA), 0.4 µL of primers (Table S2), and 3.6 µL of ddH_2_O. The thermal cycling program consisted of an initial incubation at 95 °C for three min, followed by 40 cycles of 95 °C for 10 s and annealing/extension at 55 °C for 30 s. Melting curve analysis was subsequently performed to assess amplification specificity. Relative gene expression levels were calculated using the 2^-ΔΔCt^ method (Livak and Schmittgen 2001) and normalized to two reference genes, Elongation factor 1α (*EF1α*) and ribosomal protein L4 (*RPL4*), which were selected based on their stable expression across CPB tissues and developmental stages (Moural et al. 2020; Zhu et al. 2011). Three biological replicates were analyzed for each experimental group, with two to three technical replicates per biological replicate.

### Gene cloning, recombinant protein expression, and purification

The codon-optimized, full-length coding sequence of *LdecOBP36* (GenBank accession no. XM_023168519.2) was synthesized and cloned into the pET-28a(+) vector between the NdeI and HindIII restriction sites by GenScript™. The sequence encoding the mature LdecOBP36 was subsequently subcloned into a pET His_6_ TEV LIC cloning vector (1B) (Addgene#29653) utilizing a NEBuilder^®^ HiFi DNA Assembly kit [New England Biolabs (NEB), Ipswich, MA, USA] with the primers listed in Table S2. The resulting expression construct was verified by plasmid sequencing (PlasmidSaurus™, Arcadia, CA, USA) prior to transformation into Shuffle® T7 lysY-competent *Escherichia coli* cells (NEB, Ipswich, MA, USA) for recombinant LdecOBP36 expression. *E. coli* cells harboring pET1B-LdecOBP36 expression constructs were cultured overnight in 100 mL of terrific broth (TB) supplemented with 100 µg/mL of kanamycin at 30 °C with shaking at 250 rpm. The overnight culture was then used to inoculate 1.2 L of TB supplemented with 100 µg/mL of kanamycin. Cells were grown under the same conditions until the optical density at 600nm (OD_600nm_) reached 1.0 - 1.2. The culture was then chilled on ice for 15 min before recombinant protein expression was induced by adding isopropyl β-D-1-thiogalactopyranoside (IPTG) to a final concentration of 1 mM. Following induction, the culture was incubated at 16 °C with shaking at 250 rpm for 24 h. Cells were harvested by centrifugation, and the resulting cell pellet was stored at -20 °C until protein purification.

For purification of recombinant LdecOBP36, the frozen cell pellet was resuspended in lysis buffer (50 mM NaPi, 500 mM NaCl, 10 mM imidazole, 3.3 mM NaN_3_, and 100 mM phenylmethylsulfonyl fluoride [PMSF], pH 7.6). A Pierce^TM^ EDTA-free protease inhibitor tablet (Thermo Scientific, Rockford, IL, USA) was added to minimize protein degradation. Cells were lysed by sonication on ice using a Branson Digital Sonifier SFX 150 (Branson Ultrasonics Corporation, Brookfield, CT, USA) at 70% power for three to five cycles of 30 s each. The resulting lysate was centrifugated at 18,000 x *g* for 15 min at 4 °C. The supernatant was loaded onto a Kontes® Flex-Column® gravity column containing 5 mL Ni-NTA resin. The column was subsequently washed with 10 column volumes (CV) of lysis buffer and 5 CV of washing buffer (50 mM NaPi, 500 mM NaCl, 20 mM imidazole, 3.3 mM NaN_3_, pH 7.6). Recombinant LdecOBP36 was eluted with 8 CV of elution buffer (50 mM NaPi, 300 mM NaCl, 250 mM imidazole, 3.3 mM NaN_3_, pH 7.6). The eluate was subsequently subjected to a 250-fold buffer exchange into 50 mM MES (pH 6.0). The protein sample was then injected onto a 4.7 mL HiScreen™ Capto™ adhere ImpRes column (Cytiva, Marlborough, MA, USA) connected to an NGC chromatography system (Bio-Rad Laboratories, Hercules, CA, USA). LdecOBP36 was eluted using a linear NaCl gradient (0–500 mM) in 50 mM MES (pH 6.0) over 35 CV. Next, LdecOBP36 was subjected to a 3000-fold buffer exchange into cleavage buffer (50 mM Tris, 0.5 mM EDTA, 5% glycerol, pH 8.0). To remove the His_6_ tag, LdecOBP36 was incubated with His_7_-tagged TEV protease (L56V, S135G, S219V) at a protease-to-substrate ratio of 1:5 (w/w) with shaking for 32 hours at 4 °C, followed by 3 hours at 16 °C (Raran-Kurussi et al. 2017). Following cleavage, the protein mixture was subjected to a 250-fold buffer exchange into lysis buffer and loaded onto a 5 mL HiTrap TALON® crude column (Cytiva, Marlborough, MA, USA) to isolate tag-free LdecOBP36. The tag-free LdecOBP36 was then recovered in the flow-through during column washing with lysis buffer. The protein was subsequently dialyzed twice against 20 mM Tris (pH 7.4) containing 5% methanol at a sample-to-buffer volume ratio of 1:1,000 for 12 h per dialysis step to remove endogenous ligands that could interfere with subsequent ligand-binding assays (Abendroth et al. 2025). Protein purity was assessed by SDS–PAGE, and protein concentration was determined by measuring absorbance at 280 nm using a NanoDrop One spectrophotometer. The purified protein was then flash-frozen in liquid nitrogen and stored at −80 °C until further use.

### Saturation and competitive displacement fluorescence binding assays

The apparent binding affinities of LdecOBP36 for various ligands were determined using N-Phenyl-1-naphthylamine (1-NPN) as a fluorescent reporter, following previously described methods (D’Onofrio et al. 2020). To determine the dissociation constant (*K*_d_) of the LdecOBP36–1-NPN complex, saturation binding assays were performed with 2 µM LdecOBP36 and increasing concentrations of 1-NPN (0–25 µM) in 20 mM Tris buffer (pH 7.4). The resulting saturation binding curves were fitted by nonlinear regression using GraphPad Prism 8.0 to estimate the *K*_d_. Competitive fluorescence displacement assays were subsequently performed to determine the apparent binding affinities of LdecOBP36 for the test ligands. Both LdecOBP36 and 1-NPN were maintained at a final concentration of 2 µM each, while the concentrations of competitor ligands were increased to a maximum of 90 µM. For cypermethrin and permethrin, the maximum concentration was limited to 45 µM due to ligand auto-florescence. All assays were conducted in black, flat-bottom 96-well plates (Greiner Bio-One, Kremsmünster, Austria) containing 20 mM Tris buffer (pH 7.4) at a final volume of 200 µL per well. Fluorescence intensities were recorded at 25 ± 1 °C using a Spark® multimode microplate reader (Tecan) equipped with excitation and emission filters centered at 337 and 413 nm, respectively, each with a bandwidth of 10 nm. Three biological replicates were performed for each assay. Background fluorescence was corrected by subtracting the fluorescence intensity of control wells containing only the competitor ligand and 1-NPN from that of the corresponding experimental wells containing LdecOBP36, the competitor ligand, and 1-NPN. The corrected fluorescence intensities were normalized and fitted to concentration–response curves by nonlinear regression using GraphPad Prism 8.0 to estimate the half-maximal inhibitory concentration (IC₅₀) of each competitor ligand. The apparent inhibition constant (*K*ᵢ) for each ligand was subsequently calculated using the following equation *Ki* = 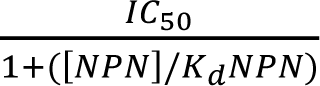 (D’Onofrio et al. 2020).

### X-ray crystallography and molecular docking

LdecOBP36 was crystallized at 20 °C using the hanging-drop vapor diffusion method. Crystallization drops were prepared by mixing equal volumes of purified LdecOBP36 (20 mg/mL) and reservoir solution containing 0.1 M Bis-Tris propane (pH 7.5) and 2.5 M ammonium sulfate. Crystals were transferred to reservoir solution supplemented with 30% glucose for cryoprotection and flash frozen before data collection. X-ray diffraction data were collected remotely at the MaCHESS beamline 7B2 of the Cornell High Energy Synchrotron Source (CHESS, Ithaca, NY, USA). X-ray diffraction data were indexed and integrated using XDS (Kabsch 2010). Space group determination and scaling were performed using POINTLESS (Evans 2006) and AIMLESS (Evans and Murshudov 2013), respectively. The crystal structure of LdecOBP36 was determined by molecular replacement using Phaser-MR (McCoy et al. 2007) within the Phenix suite (Liebschner et al. 2019), with an AlphaFold-predicted structure of LdecOBP36 (Jumper et al. 2021) serving as the search model. The initial atomic model was generated with Phenix-autobuild (Terwilliger et al. 2008), followed by iterative cycles of manual model rebuilding in Coot (Emsley et al. 2010) and refinement using phenix.refine (Afonine et al. 2012).

For molecular docking the ligands for 1-NPN, geranyl acetate, permethrin, and chlorpyrifos were obtained from the PubChem database https://pubchem.ncbi.nlm.nih.gov/ (Kim et al. 2025). Molecular docking was performed using GNINA v. 1.3.3 (McNutt et al. 2025), with the experimentally determined LdecOBP36 crystal structure serving as a rigid receptor. The search box encompassed the entire protein to allow unbiased exploration of potential ligand-binding sites. The exhaustiveness was set to 64, with a maximum of 20 docking poses generated per run. Three independent runs were performed for each ligand. To identify the putative ligand-binding pocket, homologous OBPs with experimentally determined ligand-bound structures were identified using HHpred (Zimmermann et al. 2018). The LdecOBP36 crystal structure was superimposed on five ligand-bound insect OBP structures (PDB IDs: 1OW4, 3CZ1, 3OGN, 8BXV, and 29MC) (Christodoulou et al. 2026; Lartigue et al. 2003; Liggri et al. 2023; Mao et al. 2010; Pesenti et al. 2009). Representative docking poses within the central binding cavity were selected based on their convolutional neural network (CNN) pose scores and recurrence across independent docking runs. Only poses with CNN pose scores ≥ 0.6 were retained for subsequent protein–ligand interaction analyses and structural visualization. The crystal structure of LdecOBP36 and its predicted protein–ligand interactions were analyzed using Coot (Emsley et al. 2010) and UCSF ChimeraX 1.12 (Meng et al. 2023). The volume of the ligand-binding cavity was calculated, and cavity-lining amino acid residues were identified using pyKVFinder (Guerra et al. 2021; Guerra et al. 2020). All molecular graphics were generated using UCSF ChimeraX 1.12 (Meng et al. 2023).

### RNA Interference (RNAi) and toxicological bioassays

dsRNAs targeting *LdecOBP36* and green fluorescent protein (GFP) were synthesized using an Invitrogen MEGAscript™ T7 transcription kit (Thermo Fisher Scientific, Waltham, MA, USA) with primers listed in Table S2, as previously described (Abendroth et al. 2025). Healthy adult CPBs were anesthetized with diethyl ether for 5 min before injection. Each beetle was injected with 2 µg of dsRNA in a volume of 1 µL into the penultimate abdominal pleuron using a glass capillary needle (Zhu et al. 2012). Needles were pulled from glass capillary tubes using a needle puller (Sutter Instrument, Novato, CA). Beetles injected with dsGFP served as negative controls. Proceeding injections, CPB were placed in a petri dish and provided fresh potato leaves for 24, 48 hours, and 120 hours, after which CPB were processed for knockdown efficiency analyses or toxicological assays.

Whole-antenna contact bioassays were conducted as previously described (Abendroth et al. 2025), with minor modifications. Only beetles from dsRNA treatment groups in which control mortality did not exceed 10% were included in the bioassays. Beetles were anesthetized with diethyl ether for 5 min. Chlorpyrifos and permethrin were individually dissolved in acetone at various concentrations. A 0.5 µL aliquot of the insecticide solution was applied topically to each antenna using a micropipette to ensure consistent dosing. Three biological replicates were conducted for each insecticide concentration, with each replicate consisting of five male and five female adult CPBs. Insecticide concentrations ranged from 0 to 5.25 mg/mL. Following treatment, beetles were individually housed in petri dishes and maintained at 25 ± 1 °C and 60 ± 5% relative humidity under a 16:8 L/D photoperiod. Apparent mortality was recorded at 24 h and 48 h post-treatment. Mortality was assessed using a three-step procedure adapted from our previous study (Abendroth et al. 2025). Beetles were evaluated based on (i) their response to pinching of the hind legs, (ii) their ability to right themselves within 2 min when placed on their backs, and (iii) their ability to walk at least one body length when positioned upside down on a paintbrush handle. Failure to respond to stimulation or complete the behavioral tasks was considered indicative of non-recovery from insecticide exposure. The doses causing 50% mortality (LD_50_) values for chlorpyrifos and permethrin were estimated by probit analysis using Minitab v21 (Minitab, LLC, State College, PA, USA). For subsequent RNAi-mediated toxicological bioassays, an imidacloprid concentration of 0.45 µg/µL was selected based on our previous study (Abendroth et al. 2025), whereas chlorpyrifos and permethrin concentrations of 1.55 and 8.40 µg/µL, respectively, were selected based on dose–response bioassays to approximate their respective LD_50_ values. Seven biological replicates were performed for each of the chlorpyrifos and imidacloprid treatments, and four for the permethrin treatment. Each replicate consisted of five male and five female adult CPBs, as described above. No mortality was observed in the acetone-treated controls.

### Statistical analysis

Data were assessed for normality and homogeneity of variance using the Shapiro–Wilk (Shatz 2024) and Levene’s tests (Zhou et al. 2023), respectively. Differences in *LdecOBP36* expression among developmental stages and adult tissues were evaluated using separate Kruskal–Wallis tests, followed by Dunn’s post hoc tests with Bonferroni correction for multiple pairwise comparisons (Dinno 2015). Differences between two independent groups were assessed using Student’s *t*-tests. Statistical significance was established at *p* < 0.05. Statistical analyses were performed using JMP v17.0 (SAS Institute, Cary, NC, USA).

## Results

### Gene expression profiles of *LdecOBP36*

Among the adult tissues examined, *LdecOBP36* exhibited the highest relative expression in heads with antennae in both males and females, with comparatively low expression in other tissues (Fig. 1a). Further examination of antennae and heads separately revealed that *LdecOBP36* expression was significantly higher in the antennae than in heads without antennae in both sexes (Fig. 1b). No significant difference in antennal expression was observed between males and females (Fig. 1b). Together, these results demonstrate that *LdecOBP36* expression was predominantly localized to the antennae of adult CPBs (Fig. 1c). Furthermore, *LdecOBP36* expression was approximately 3.2-fold higher in adult females of the insecticide-resistant strain than in those of the susceptible strain (Fig. 1d).

**Fig. 1.**
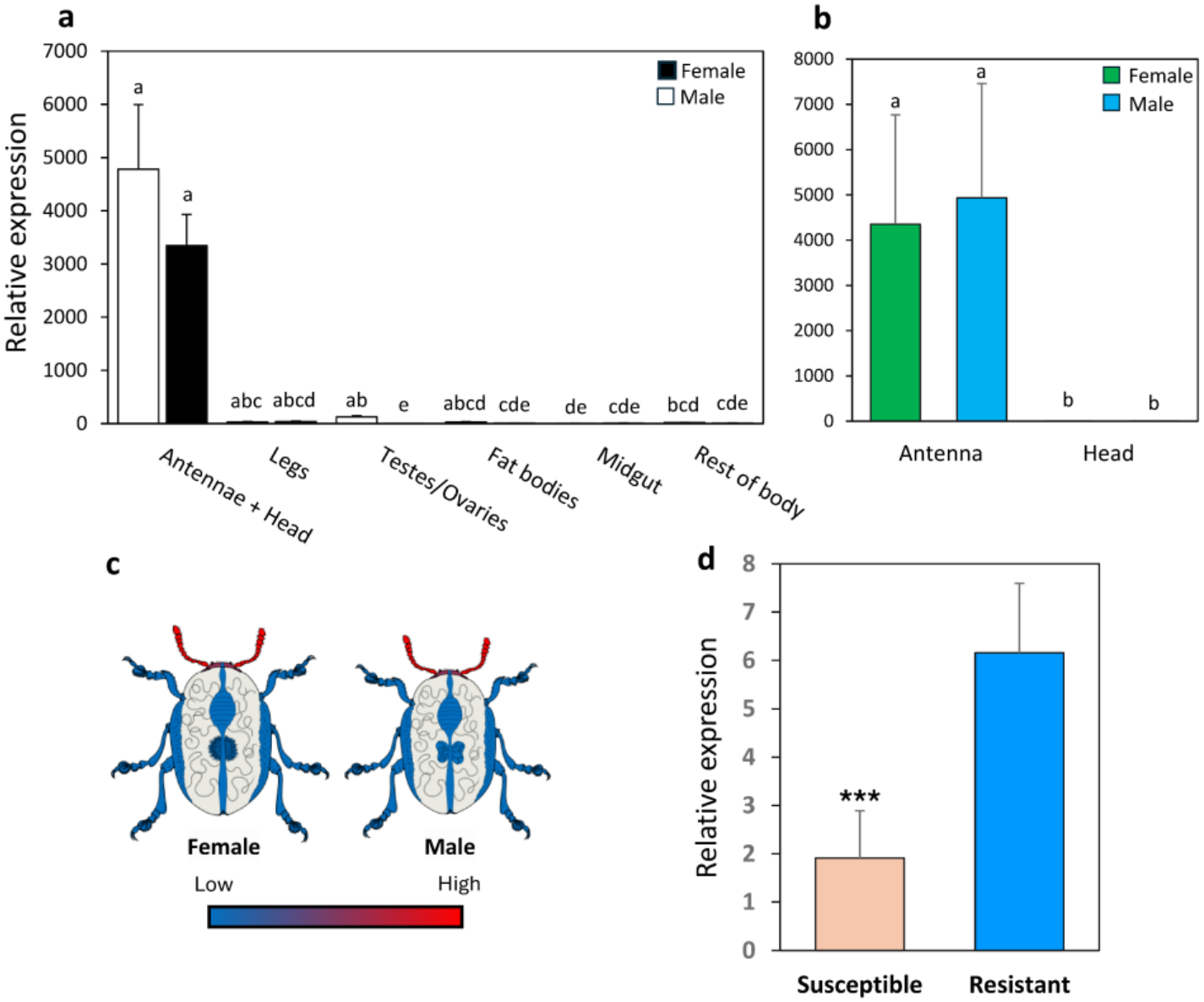
Expression profiles of *LdecOBP36*. a) Relative expression of *LdecOBP36* in heads with antennae, legs, reproductive organs (testes or ovaries), fat bodies, midguts, and the remaining body tissues of adult males and females. b) Relative expression of *LdecOBP36* in antennae and heads without antennae of adult males and females. c) Schematic heatmap illustrating the spatial expression pattern of *LdecOBP36* in adult males and females. Red and blue indicate high and low relative expression, respectively. d) Relative expression of *LdecOBP36* in adult females of insecticide-susceptible and insecticide-resistant strains. Data shown are mean ± SE (n = 6 to 15). Different letters indicate significant differences relative to *LdecOBP36* gene expression among developmental stages and tissues at p < 0.05 (Kruskal–Wallis test followed by Dunn’s multiple comparisons). *** stands for *P* < 0.0001 based on student’s t-test.

### Sequence characterization and phylogenetic analysis of LdecOBP36

The coding sequence of *LdecOBP36* comprises 432 base pairs, including the stop codon, and encodes a 143 amino-acid precursor containing a predicted 25-amino-acid N-terminal signal peptide. The mature protein consisted of 118 amino acid residues, with a predicted molecular mass of 13.54 kDa and a theoretical isoelectric point (pI) of 4.51. Multiple sequence alignment revealed six conserved cysteine residues characteristic of classic OBPs (Fig. S1a). Phylogenetic analysis further revealed that LdecOBP36 clustered with three classic OBPs from *Tomicus* bark beetles (TminOBP9, TyunOBP9, and TbreOBP9) (Fig. S1b). Notably, all three OBP9 orthologs have previously been reported to exhibit the highest binding affinity for chlorpyrifos among the ligands tested (Lu et al. 2025).

### Ligand-binding properties of recombinant LdecOBP36

SDS–PAGE analysis revealed a single predominant band following sequential chromatographic purification and TEV protease digestion, indicating a high degree of purity of recombinant LdecOBP36 (Fig. 2a). The increased electrophoretic mobility of LdecOBP36 following TEV protease digestion was consistent with the removal of the His₆ tag. Purified LdecOBP36 exhibited saturable binding to the fluorescent probe 1-NPN (Fig. 2b). Nonlinear regression of the saturation binding data using a one-site binding model accounting for ligand depletion yielded an apparent dissociation constant *K_d_* of 9.53 ± 1.07 µM (Fig. 2b), supporting the use of 1-NPN as a fluorescent reporter in subsequent competitive displacement assays. A total of 25 compounds were evaluated for their binding affinities to LdecOBP36, including 14 pesticides, six plant volatiles, four plant allelochemicals, and the male-produced CPB aggregation pheromone (*S*)-CPB I (Dickens et al. 2002). Among the pesticides examined, two organophosphates (coumaphos and chlorpyrifos) and three pyrethroids (cypermethrin, permethrin, and tetramethrin) exhibited the highest apparent binding affinities for LdecOBP36, with *K*ᵢ values ranging from 4.50 to 16.48 µM (Fig. 4c and Table 1). Coumaphos exhibited the highest apparent binding affinity (*K*ᵢ = 4.50 µM), followed by cypermethrin (*K*ᵢ = 7.59 µM), permethrin (*K*ᵢ = 9.39 µM), chlorpyrifos (*K*ᵢ = 10.74 µM), and tetramethrin (*K*ᵢ = 16.48 µM). Among the natural compounds examined, geranyl acetate exhibited the highest apparent binding affinity for LdecOBP36 (*K*ᵢ = 16.48 µM), followed by chlorogenic acid (*K*ᵢ = 71.96 µM) (Fig. 2d and Table 1). In contrast, the remaining plant allelochemicals and all six plant volatiles exhibited limited or negligible displacement of 1-NPN within the concentration range tested. The male-produced aggregation pheromone (*S*)-CPB I also exhibited concentration-dependent displacement of 1-NPN, reaching approximately 40% displacement at the highest concentration tested (90 µM) (Fig. 2d).

**Fig. 2.**
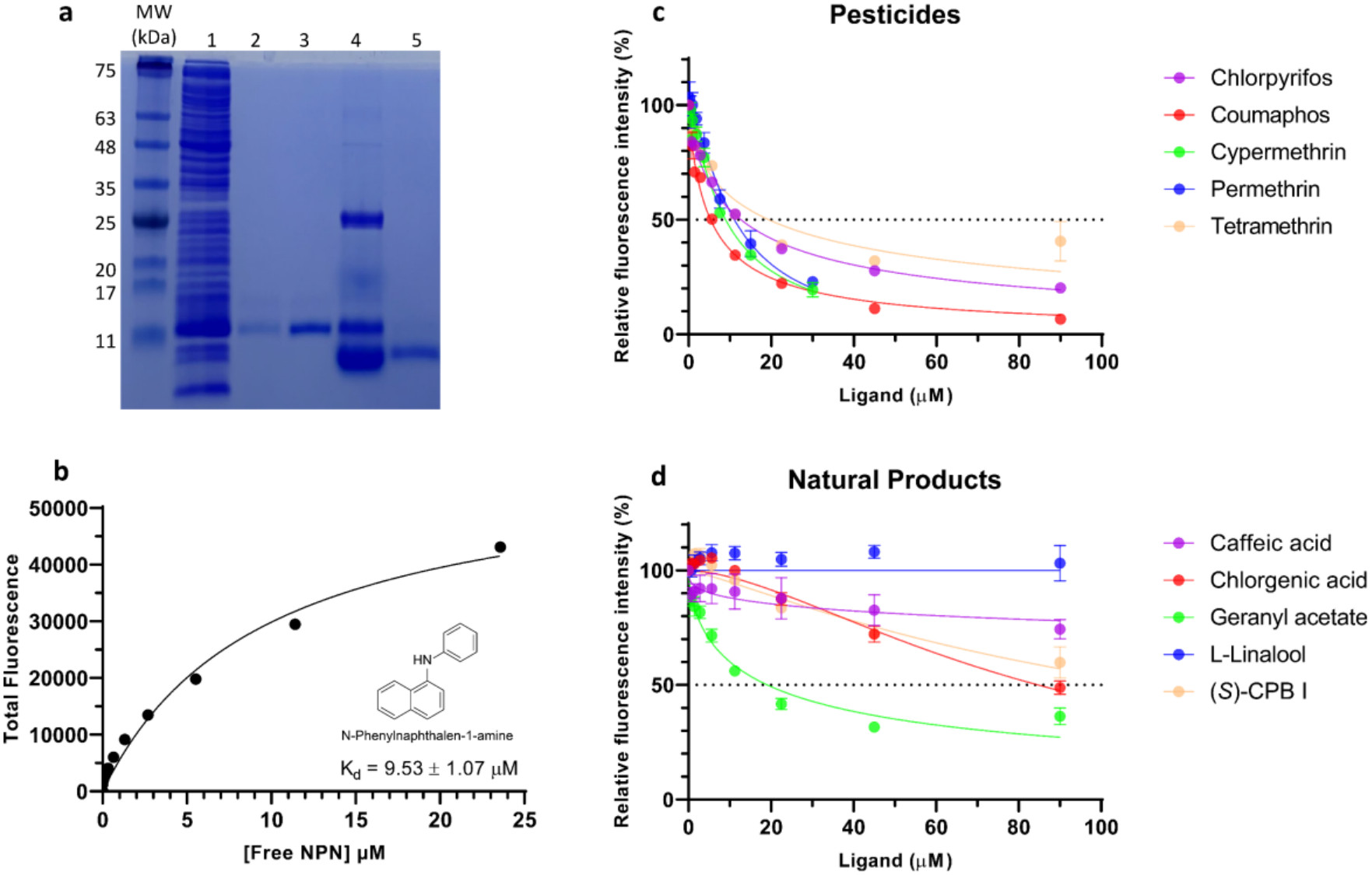
SDS-PAGE gel of recombinant purified LdecOBP36 protein and Saturation binding curve of the fluorescent reporter 1-NPN to LdecOBP36. a) SDS-PAGE gel depicting the purification of LdecOBP36 protein. 1, supernatant; 2, metal affinity column elution; 3, anion exchange column elution; 4, TEV protease incubated with LdecOBP36 protein, yielding 6x-His cut and uncut LdecOBP36; 5, final 6x-His-cut purified LdecOBP36 protein. b) Binding affinity of purified recombinant LdecOBP36 protein toward fluorescent reporter 1-NPN, with dissociation constant (Kd) indicated. c) Competitive binding assay inhibition curves of selected pesticides to LdecOBP36. d) Competitive binding assay inhibition curves of selected natural products to LdecOBP36. Data shown are mean ± SD (n=3). The dashed line stands for the 50% fluorescence intensity threshold.

**Table 1.**
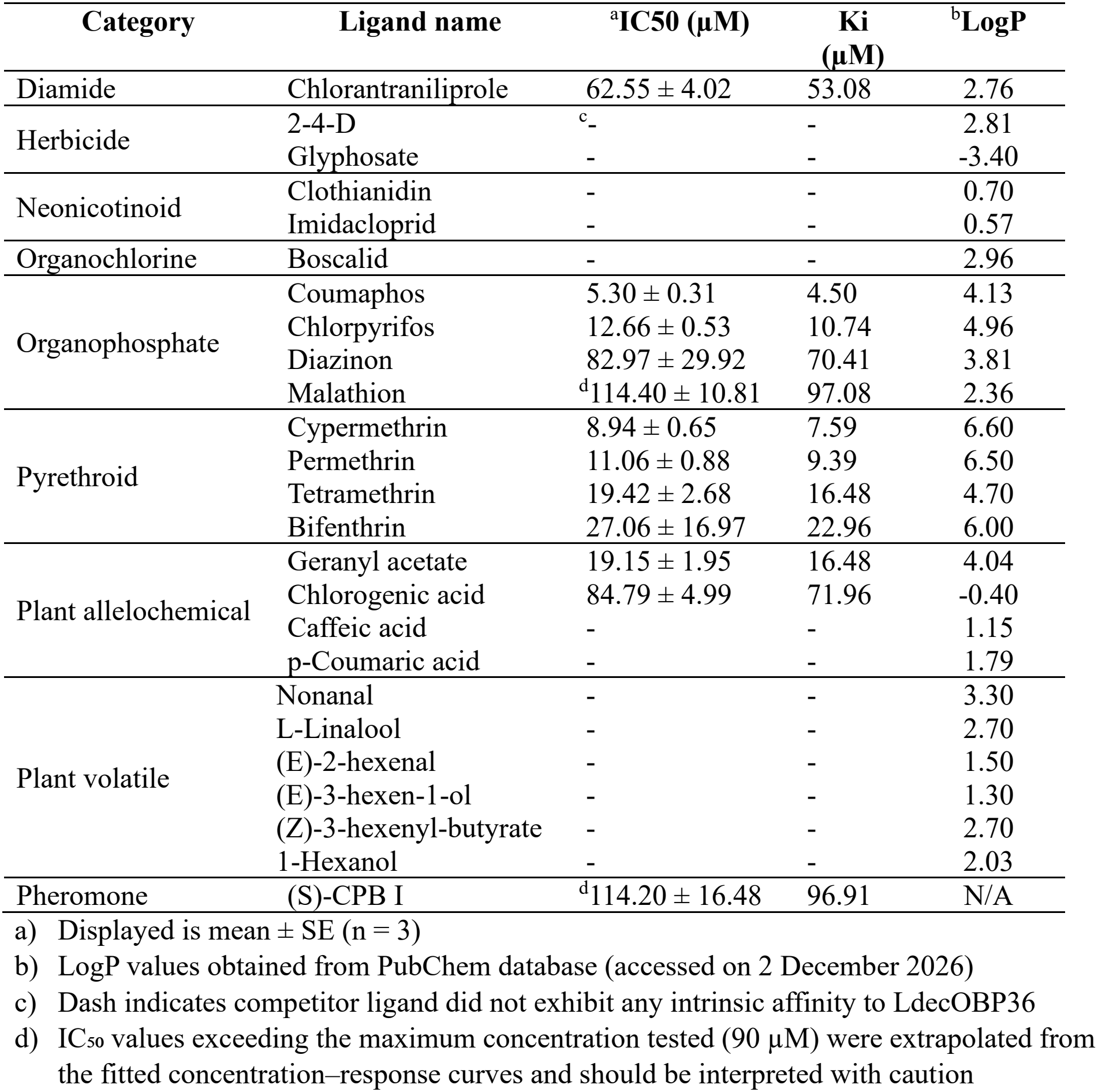
Binding data of competitor ligands to LdecOBP36.

### Crystal structure of LdecOBP36 and molecular docking analysis

The crystal structure of LdecOBP36 was determined at 1.06 Å resolution in space group P6_1_, with final *R*_work_ and *R*_free_ values of 0.143 and 0.156, respectively (Table 2). LdecOBP36 adopted a predominantly α-helical fold comprising six α-helices stabilized by three disulfide bridges, a hallmark of classical insect OBPs (Fig. 3a). The three disulfide bridges connected Cys18-Cys49, Cys45-Cys97, and Cys87-Cys106, respectively. The six α-helices surrounded a central hydrophobic binding cavity with a calculated volume of 784.3 Å^3^, as determined using pyKVFinder (Fig. 3b) (Guerra et al. 2021; Guerra et al. 2020). Several hydrophobic and aromatic residues, including Leu50, Met51, Trp56, Leu80, Met107, Trp115, and Phe116, lined the binding cavity and contributed to its hydrophobic character. The presence of Asn104 within the cavity also provided a potential site for polar interactions with ligands.

**Table 2.** Data collection and refinement for LdecOBP36.

| **LdecOBP36** | **PDB – 41IW** |
|---|---|
| ***Data collection*** |  |
| Wavelength (A) | 0.8857 |
| Resolution range (A) | 26.57-1.06 (1.08-1.06) |
| Space group | P61 |
| ***Cell dimensions*** |  |
| a, b, c (A) | 53.14, 53.14, 81.55 |
| α, β, γ (◦) | 90.00, 90.00, 120.00 |
| Total reflections | 945754 (13880) |
| Unique reflections | 58329 (3536) |
| Multiplicity | 16.2 (3.9) |
| Completeness (%) | 95.77 (72.96) |
| Mean I/sigma(I) | 20.49 (2.15) |
| Wilson B-factor | 12.32 |
| R-merge | 0.078 (0.46) |
| R-meas | 0.080 (0.53) |
| R-pim | 0.018 (0.26) |
| CC1/2 | 0.999 (0.81) |
| CC* | 1.000 (0.95) |
| ***Refinement*** |  |
| Reflections used in refinement | 56742 (3071) |
| Reflections used for R-free | 1940 (97) |
| R-work | 0.143 (0.206) |
| R-free | 0.156 (0.224) |
| Number of non-hydrogen atoms | 1294 |
| Macromolecules | 1102 |
| Ligands | 10 |
| Solvent | 182 |
| Protein residues | 134 |
| RMS(bonds) | 0.017 |
| RMS(angles) | 1.31 |
| Ramachandran favored (%) | 96.97 |
| Ramachandran allowed (%) | 3.03 |
| Ramachandran outliers (%) | 0.00 |
| Rotamer outliers (%) | 0.00 |
| Clashscore | 2.33 |
| Average B-factor | 16.56 |
| Macromolecules | 14.89 |
| Ligands | 17.02 |
| Solvent | 26.65 |

*Numbers in parentheses are for highest shell*

**Fig. 3.**
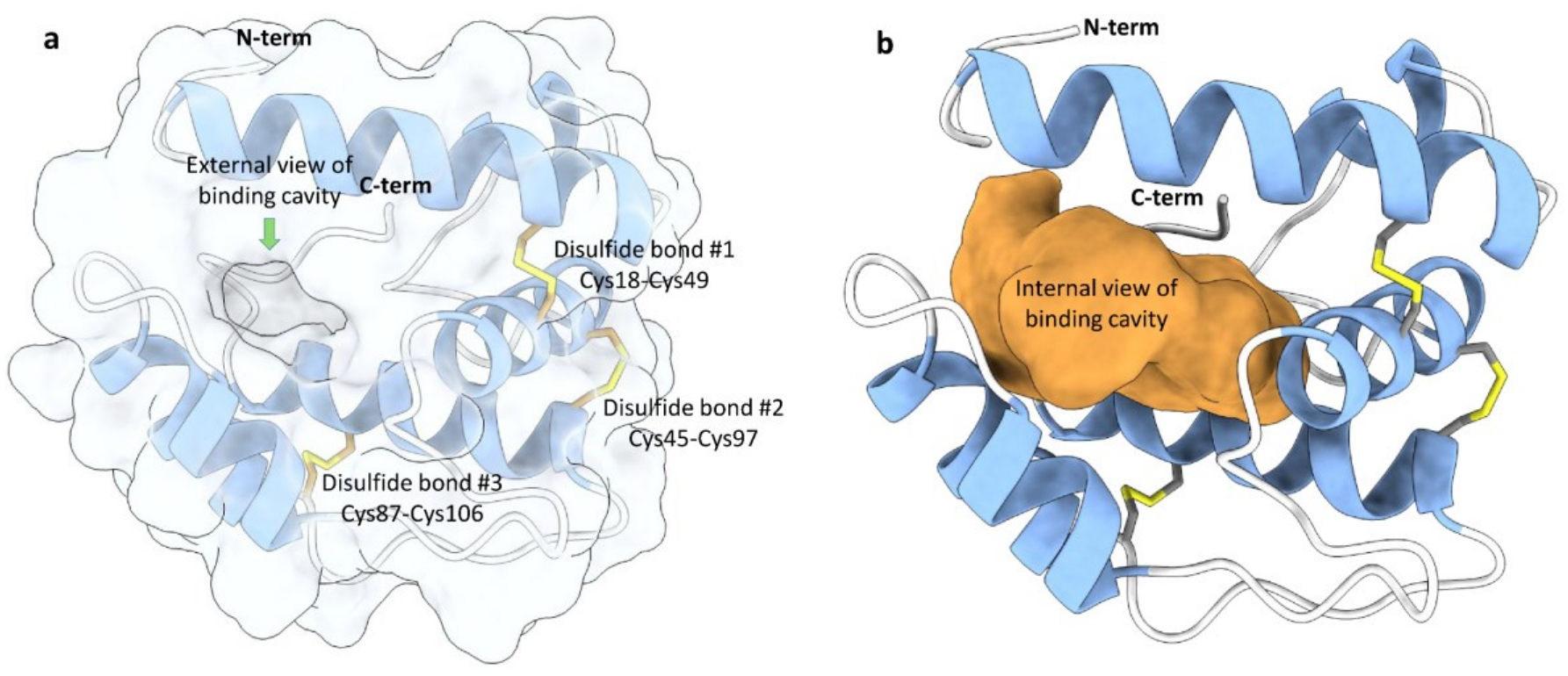
Crystal structure and internal binding cavity of LdecOBP36. a) Overall crystal structure of LdecOBP36. The protein consists of six α-helices stabilized by three disulfide bridges formed between Cys18–Cys49, Cys45–Cys97, and Cys87–Cys106. The α-helices are shown in light blue, connecting loops in white, and disulfide bridges in yellow. The molecular surface is shown in transparent white, and the binding cavity entrance is displayed. b) Ribbon representation of LdecOBP36 showing the internal hydrophobic cavity (orange) enclosed by the surrounding α-helices. Molecular graphics were generated using UCSF ChimeraX.

Structural superposition of LdecOBP36 (PDB ID: 41IW) with five previously characterized insect OBPs and PBPs revealed a conserved overall α-helical architecture (Fig. S2). Among these proteins, CquiOBP1 (PDB ID: 3OGN) exhibited the lowest Cα root-mean-square deviation (RMSD) of 2.37 Å over 118 aligned atom pairs, followed by AgamOBP5 (8BXV, 3.38 Å over 115 pairs), LmaPBP (1OW4, 4.54 Å over 111 pairs), AgamOBP9 (29MC, 5.63 Å over 115 pairs), and ASP1 (3CZ1, 7.13 Å over 117 pairs). Despite the conserved overall fold, variations were observed in the relative orientations of individual α-helices and the conformations of connecting loops surrounding the ligand-binding cavities.

Molecular docking of 1-NPN, geranyl acetate, permethrin, and chlorpyrifos into the crystal structure of LdecOBP36 predicted that all four ligands occupied the central hydrophobic cavity but adopted distinct binding orientations and exhibited different interactions with surrounding amino acid residues (Fig. 4). Molecular docking of 1-NPN yielded several favorable binding poses, some of which were consistently recovered across independent docking runs. Structural superposition revealed that the representative 1-NPN pose occupied a region corresponding to the crystallographically determined ANS-binding site in LmaPBP (PDB ID: 1OW4) (Lartigue et al. 2003). This pose yielded a Vina docking score of −8.97 kcal ⋅ mol⁻¹ and a CNN pose score of 0.840. The ligand was positioned near several hydrophobic residues, including Leu50, Trp56, Leu80, Met107, Phe116, and Ile118 as well as the polar residue Asn104 (Fig. 4a). Geranyl acetate was also predicted to occupy the same central cavity as 1-NPN, with the selected pose yielding a Vina docking score of −6.36 kcal ⋅ mol⁻¹ and a CNN pose score of 0.743. Compared with 1-NPN, geranyl acetate was additionally positioned near Leu79 and Trp115 (Fig. 4b). The representative binding pose of geranyl acetate was consistently recovered across all three independent docking runs. For permethrin, the selected (1R,3S)-trans isomer yielded a Vina docking score of −10.04 kcal ⋅ mol⁻¹ and a CNN pose score of 0.700. Nineteen amino acid residues were located within 4 Å of the docked ligand, including Trp56, Ile76, Leu80, Met107, Trp115, Phe116, and Ile118 (Fig. 4c). The selected chlorpyrifos binding pose yielded a Vina docking score of −6.62 kcal mol⁻¹ and a CNN pose score of 0.880. Residues surrounding the docked ligand included Leu50, Met51, Trp56, Asn104, Met107, Trp115, Phe116, and Ile118 (Fig. 4d). Despite differences in their chemical structures and predicted binding orientations, all four ligands occupied partially overlapping regions of the central hydrophobic cavity. Six residues, Leu50, Met51, Trp56, Met107, Phe116, and Ile118, were consistently positioned near all four docked ligands (Fig. 4a–d).

**Fig. 4.**
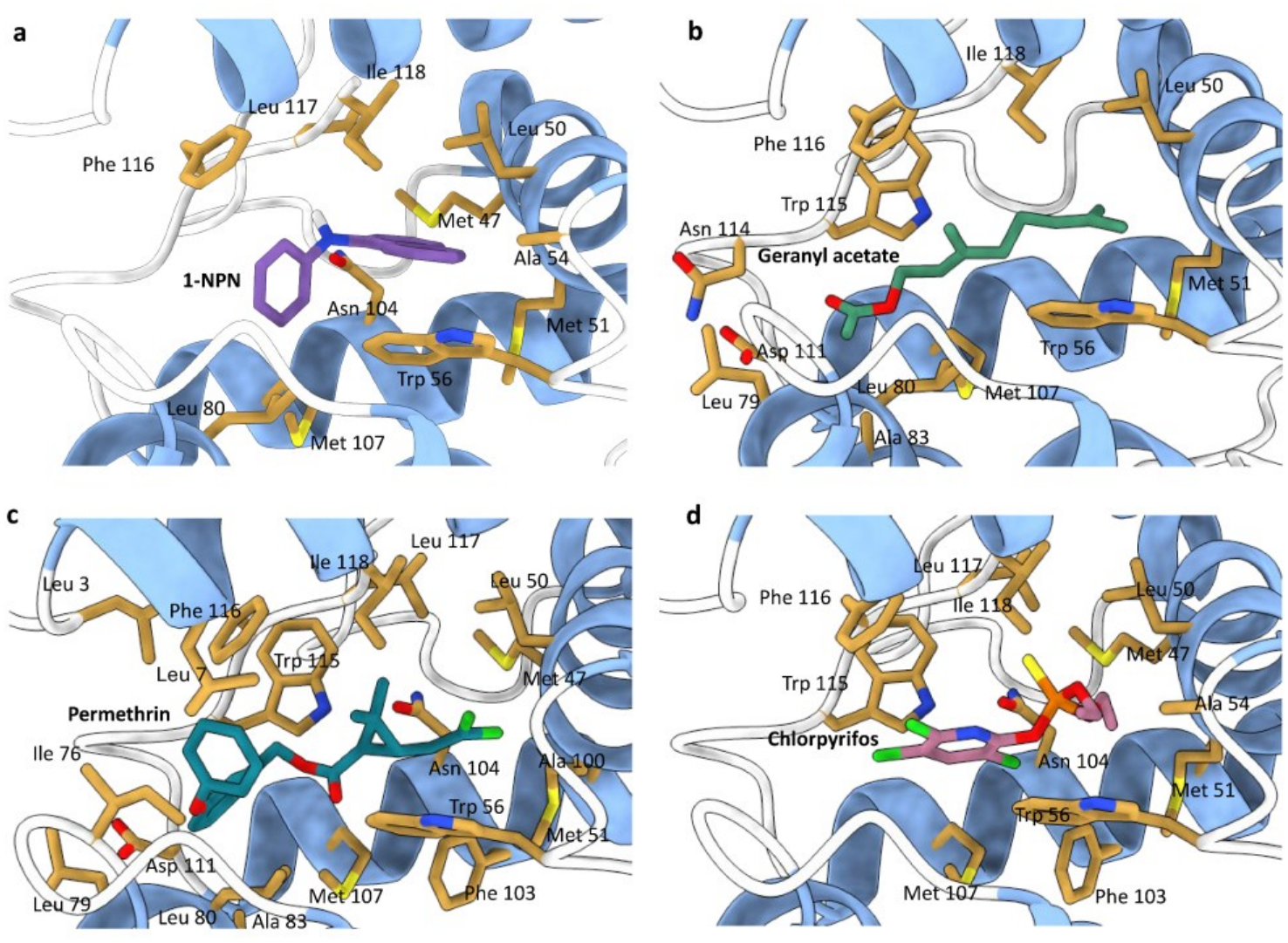
Predicted ligand-binding configurations within the hydrophobic cavity of LdecOBP36. Molecular docking was performed using GNINA with the crystal structure of LdecOBP36. Representative docked configurations of a) 1-NPN (purple), b) geranyl acetate (green), c) (1R,3S)-trans-permethrin (cyan), and d) chlorpyrifos (pink) are shown within the internal binding cavity. Amino acid residues surrounding the predicted ligand-binding regions are displayed as gold sticks, with the protein α-helices shown in light blue and connecting loops in white. The predicted binding regions are predominantly hydrophobic, with Leu50, Met51, Trp56, Met107, Phe116, and Ile118 positioned near all four ligands. The illustrated poses represent selected computational binding configurations rather than experimentally determined ligand orientations. Molecular graphics were generated using UCSF ChimeraX.

### Effects of *LdecOBP36* knockdown on insecticide susceptibility in adult CPB

The knockdown efficiency of *LdecOBP36* was evaluated at 24 h, 48 h, and 120 h following dsRNA injection, with the greatest reduction in expression observed at 48 h (Fig. 5a). At this time point, *LdecOBP36* expression was reduced by 70% relative to the dsGFP-treated control, whereas the expression of another antenna-specific OBP gene, *LdecOBP33*, remained unaffected (Fig. 5b). These results support the specificity of *LdecOBP36* silencing. Accordingly, subsequent insecticide bioassays were initiated 48 h after dsRNA injection.

**Fig. 5.**
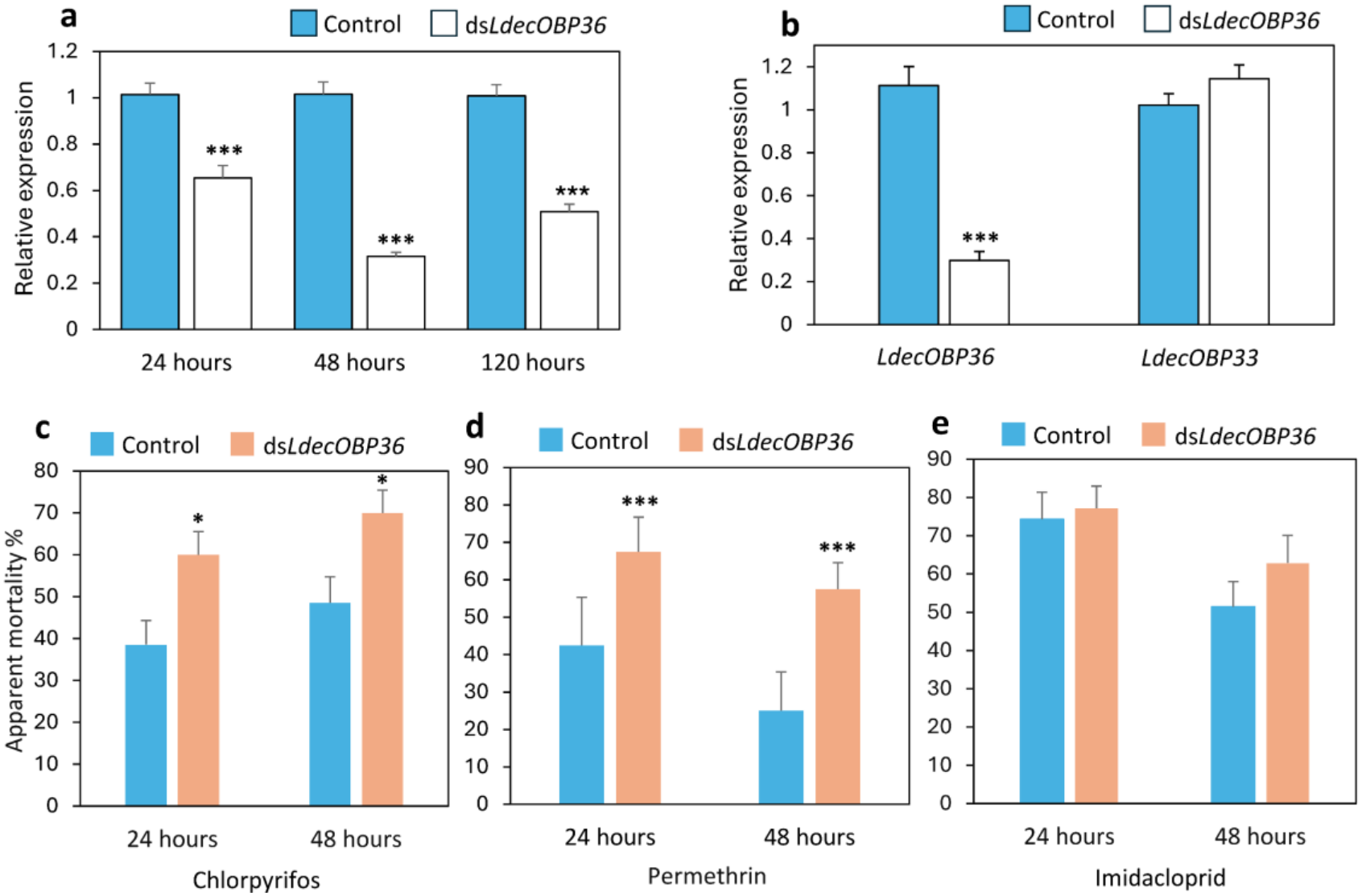
RNAi-mediated silencing of *LdecOBP36* and its effects on insecticide susceptibility in adult CPBs. a) Relative expression of *LdecOBP36* at 24, 48, and 120 h following injection of ds*LdecOBP36* or ds*GFP* (control). b) Relative expression of *LdecOBP36* and *LdecOBP33* at 48 h post-injection to evaluate knockdown efficiency and potential off-target effects. c–e) Mortality of adult CPBs at 24 and 48 h following topical application of c) chlorpyrifos, d) permethrin, and e) imidacloprid to both antennae at 48 h post-injection. Asterisks indicate significant differences between ds*LdecOBP36*-treated and control groups based on Student’s *t*-test (* *P* < 0.05, *** *P* < 0.001).

Silencing of *LdecOBP36* differentially affected the susceptibility of adult CPBs to the three insecticides examined. Knockdown of *LdecOBP36* increased susceptibility of adult CPB to chlorpyrifos, with apparent mortality increasing by 20% and 22% at 24 and 48 h post-exposure, respectively, compared with dsGFP-treated controls (Fig. 5c). Similarly, silencing of *LdecOBP36* significantly increased susceptibility of adult CPB to permethrin, resulting in increases in apparent mortality of 25% and 32.5% at 24 and 48 h post-exposure, respectively (Fig. 5d). In contrast, no significant differences in apparent mortality were observed between *LdecOBP36*-silenced and control beetles following imidacloprid exposure at either time point (Fig. 5e).

## Discussion

Although insect OBPs have traditionally been associated with chemical communication, accumulating evidence suggests that their ligand-binding properties may also contribute to xenobiotic adaptation (Abendroth et al. 2023; Deng et al. 2025b; Ingham et al. 2020). However, the structural and molecular mechanisms underlying OBP-mediated insecticide resistance remain poorly understood. In the present study, we integrated biochemical, structural, and functional approaches to investigate the contribution of LdecOBP36 to insecticide susceptibility in CPB. The preferential binding of LdecOBP36 to selected organophosphate and pyrethroid insecticides, the structural features of its hydrophobic binding cavity, and the insecticide-specific effects of *LdecOBP36* silencing collectively provide converging evidence for insecticide sequestration as a potential mechanism of OBP-mediated chemical defense.

Consistent with a potential role in insecticide resistance, *LdecOBP36* expression was approximately 3-fold higher in the insecticide-resistant strain than in the susceptible strain (Fig. 1d). Elevated expression of OBPs has also been reported in several insect pest species, including the brown planthopper (*Nilapavarta lugens*) and the cotton aphid (*Aphis gossypii*) (Deng et al. 2025b; Wang et al. 2025; Zhang et al. 2022). More direct functional evidence has been reported in the green peach aphid (*Myzus persicae*), in which MperOBP3 and MperOBP7 exhibited strong binding affinities for chlorpyrifos, and silencing each gene independently increased susceptibility to this insecticide (Xiao et al. 2024). Together with our competitive binding and RNAi results, these observations suggest that LdecOBP36 may contribute to insecticide resistance by modulating insecticide bioavailability through reversible sequestration. A potential mechanistic explanation emerges from studies of odorant buffering in *Drosophila melanogaster*. Larter et al. proposed that Obp28a buffers rapid fluctuations in odorant availability within the perireceptor environment through reversible ligand binding and release (Larter et al. 2016). Subsequent structural and functional studies revealed considerable conformational plasticity of Obp28a upon ligand binding and demonstrated its contribution to the detection of specific odorants, including β-ionone (Gonzalez et al. 2020). These findings highlight the potential of OBPs to modulate sensory responses in a ligand- and context-dependent manner. By analogy, LdecOBP36 may buffer fluctuations in insecticide availability within the perireceptor environment through reversible sequestration, thereby reducing the peak concentration of free insecticides following antennal exposure. Although subsequent release of bound insecticides could prolong exposure, the protective effect of sequestration may depend on whether redistribution or metabolic clearance limits their subsequent access to neuronal targets (Abendroth et al. 2023). Given that insect antennae represent a primary interface between insects and their chemical environment, elevated expression of *LdecOBP36* may provide an adaptive advantage by enhancing this buffering capacity. Whether LdecOBP36 also contributes to behavioral avoidance through the olfactory detection of insecticides remains an open question.

The preferential binding of LdecOBP36 to several organophosphate and pyrethroid insecticides raises an important question regarding the structural determinants of its ligand selectivity. The high-resolution crystal structure of LdecOBP36 provides molecular insights into its capacity to accommodate structurally diverse insecticides. The six α-helices of LdecOBP36 enclose a central hydrophobic cavity (784.3 Å³) lined with hydrophobic and aromatic residues (Fig. 3). Molecular docking predicted that 1-NPN, geranyl acetate, permethrin, and chlorpyrifos occupy partially overlapping regions of this cavity despite differences in their molecular structures and binding orientations (Fig. 4). The consistent proximity of Leu50, Met51, Trp56, Met107, Phe116, and Ile118 to all four docked ligands suggests that these hydrophobic and aromatic residues may collectively facilitate the accommodation of structurally diverse ligands within the binding cavity of LdecOBP36. A role for aromatic residues in organophosphate binding has also been reported for AlepGOBP2 in *Athetis lepigone* (Zhang et al. 2021). Although LdecOBP36 generally exhibited higher apparent binding affinities for lipophilic insecticides, lipophilicity alone could not fully explain its ligand selectivity. For example, coumaphos exhibited a higher apparent binding affinity than either permethrin or cypermethrin despite its lower log *P* value (Table 1). These observations suggest that ligand recognition by LdecOBP36 may depend on a combination of hydrophobic interactions, molecular geometry, and the spatial arrangement of residues lining the binding cavity. Furthermore, chlorpyrifos and permethrin exhibited similar apparent binding affinities despite markedly different Vina docking scores, highlighting the limitations of docking scores in predicting experimental binding affinities. Together, these structural and biochemical findings provide a molecular basis for the potential sequestration of chemically diverse insecticides by LdecOBP36.

Our previous characterization of LdecOBP33 provided functional evidence linking olfaction and insecticide resistance in CPB. LdecOBP33 exhibited broad binding affinities for plant volatiles and insecticides, and silencing *LdecOBP33* impaired host plant localization and increased susceptibility to imidacloprid (Abendroth et al. 2025). In contrast, LdecOBP36 exhibited limited affinity for most of the plant volatiles examined but preferentially bound several organophosphate and pyrethroid insecticides. Consistent with these binding profiles, silencing *LdecOBP36* increased susceptibility to chlorpyrifos and permethrin but had no detectable effect on imidacloprid susceptibility. Despite their similar patterns of antennal expression and elevated transcript abundance in insecticide-resistant beetles, these two OBPs appear to differ in their ligand selectivity and contributions to insecticide susceptibility, suggesting functional diversification among antennal OBPs in CPB. Interestingly, despite its limited affinity for most plant volatiles examined, LdecOBP36 exhibited relatively strong binding affinity for geranyl acetate (Fig. 2d; Table 1), a naturally occurring monoterpene ester (Shalit et al. 2003; Wu et al. 2018). This finding raises the possibility that LdecOBP36 participates in the recognition of other plant-derived chemical cues, although the ecological relevance of this interaction remains unclear. In addition, the male-produced aggregation pheromone (*S*)-CPB I partially displaced 1-NPN from LdecOBP36, reaching approximately 40% displacement at 90 µM (Fig. 2d; Table 1). The inability of (*S*)-CPB I to displace half of the fluorescent reporter suggests relatively weak competition under our assay conditions. For comparison, beetle OBPs have been reported to bind aggregation pheromones such as (*S*)-cis-verbenol (IC₅₀ = 16.2 µM) in *Xyleborus affinis* and ferrugineol in *Rhynchophorus ferrugineus* (Huang et al. 2023; Wang et al. 2024). Although synthetic (*S*)-CPB I has been shown to attract both male and female CPBs under laboratory conditions (Dickens et al. 2002), its attractiveness under field conditions has been variable, potentially limiting its application in behavioral pest management (Kuhar et al. 2012; Kuhar et al. 2006). It also remains unclear whether additional male-produced volatile components contribute to the aggregation response. Furthermore, behavioral and field studies have provided evidence for a distinct female-produced chemical signal involved in male attraction (Haber and Weber 2022; Weber et al. 2020), highlighting the complexity of chemical communication in CPB. Nevertheless, the observed *in vitro* interaction between LdecOBP36 and (*S*)-CPB I alone is insufficient to establish either the biological efficacy of the pheromone or a physiological role for LdecOBP36 in pheromone perception.

## Conclusion

Our findings provide converging biochemical, structural, and functional evidence supporting LdecOBP36-mediated insecticide sequestration as a potential mechanism of chemical defense in CPB. Although direct evidence of sequestration *in vivo* remains to be established, future studies should elucidate how OBP-mediated sequestration influences insecticide bioavailability and interacts with established detoxification pathways. Overall, these findings broaden our understanding of the roles of insect OBPs in nonclassical mechanisms of insecticide resistance and underscore their potential importance as modulators of insecticide efficacy in pest management.

## Acknowledgements

We thank Drs. Blair Siegfried, Michael Wolfin, Cristina Rosa, and Rudolf Schilder (The Pennsylvania State University) for their valuable comments and suggestions on an earlier draft of the manuscript. We also thank Dr. Jennifer Thaler (Cornell University) for generously providing (*S*)-CPB I and Dr. Sujay Paranjape for facilitating its transfer to our lab. This work is based on research conducted at the Center for High-Energy X-ray Sciences (CHEXS), which is supported by the National Science Foundation (BIO, ENG and MPS Directorates) under award DMR-2342336, and the Macromolecular Diffraction at CHESS (MacCHESS) facility, which is supported by award P30GM124166 from the National Institute of General Medical Sciences and the National Institutes of Health.

## Author contributions

Conceived and designed the study: FZ, TWM, JAA. Performed the experiments and analyzed data: JAA, TWM, SB, AAu, DCW; literature search: JAA, TWM, DCW, FZ; writing-original draft: JAA, TWM, FZ; writing-review and editing: JAA, TWM, DCW, AAl, FZ; designed figures and tables: JAA, TWM, SB, AH, FZ; supervision: FZ. All authors read and approved the manuscript.

## Funding

This work was supported by NSF CAREER IOS-2144082 and the USDA National Institute of Food and Federal Appropriations under Hatch Project #PEN04938 and Accession #7006507 (to F.Z.). T.W.M. was supported by a USDA NIFA postdoctoral fellowship, grant #2020-67034-31780/project accession #1022959 (2020-2022), and USDA NIFA Hatch Project #PEN04897 and Accession #7005652.

## Data availability

The 3D structure data generated from this study has been deposited in the PDB (ID: 41IW). Additional data supporting the conclusions of this study are available from the corresponding author (FZ) upon reasonable request.

## Notes

### Competing Interest Statement

The authors have declared no competing interest.

