## Supplementary Figure S1-2 and Table S1-2 for "Converging evidence for odorant-binding protein-mediated insecticide sequestration in the Colorado potato beetle, *Leptinotarsa decemlineata*"

### Supplementary data

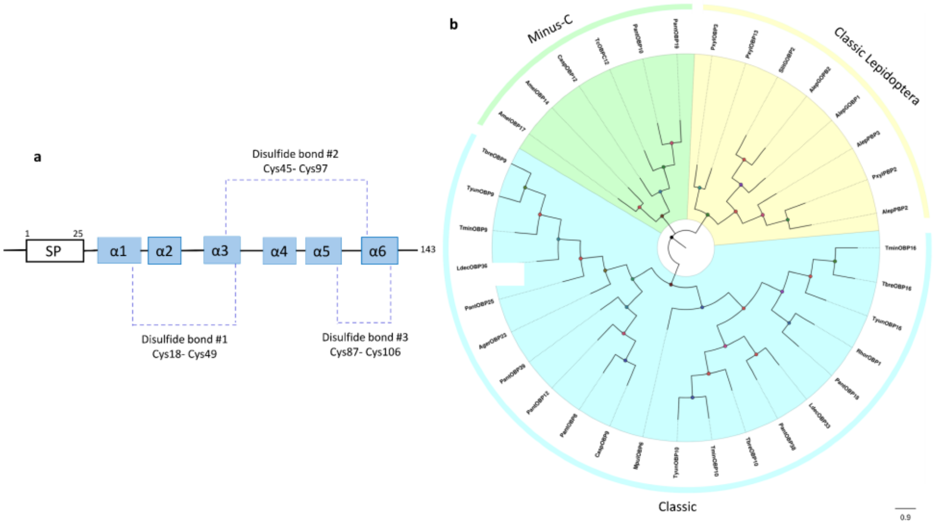


**Fig. S1.** Secondary structure and phylogenetic analysis of LdecOBP36 with other insect OBPs. a) Schematic diagram of the secondary structure of LdecOBP36. SP denotes the signal peptide, and α1–α6 indicate the six α-helices. Dashed lines represent the three conserved disulfide bridges formed between cysteine residues. Cysteine residues are numbered according to their positions in the mature LdecOBP36 protein, excluding the N-terminal signal peptide. b) Phylogenetic analysis of LdecOBP36 with other insect OBPs that have reported to be involved in pesticide resistance. Green (Minus-C OBPs), Yellow (Lepidoptera classic OBPs), and blue (classic OBPs).

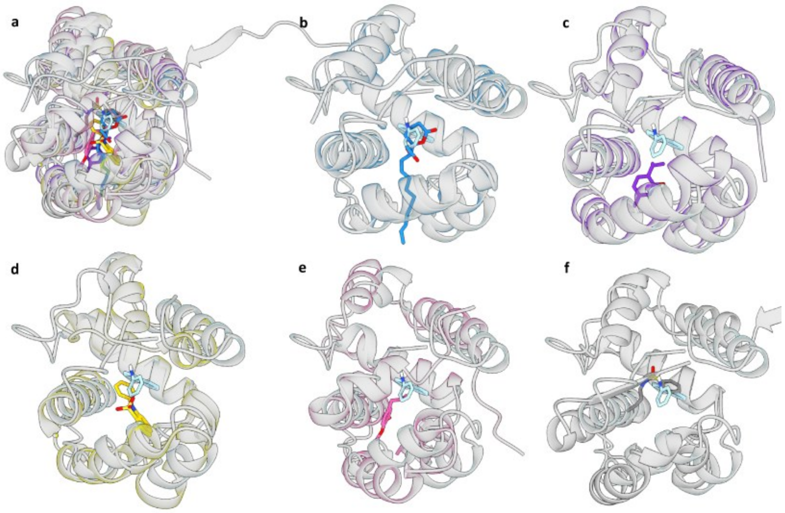


**Fig. S2.** Structural superposition of LdecOBP36 with previously characterized insect odorant and pheromone-binding proteins. a) Structural superposition of LdecOBP36 (light blue) and all five homologous proteins. (b–f) Pairwise structural superpositions of LdecOBP36 (light blue) with b) CquiOBP1 (PDB ID: 3OGN; blue), c) AgamOBP5 (PDB ID: 8BXV; purple), d) LmaPBP (PDB ID: 1OW4; yellow), e) AgamOBP9 (PDB ID: 29MC; pink), and f) ASP1 (PDB ID: 3CZ1; gray). Structural superpositions were performed using UCSF ChimeraX, with LdecOBP36 chain A as the reference. The resulting Cα root-mean-square deviations (RMSDs) were 2.371 Å (118 aligned residues), 3.384 Å (115 residues), 4.541 Å (111 residues), 5.629 Å (115 residues), and 7.134 Å (117 residues), respectively. RMSDs were calculated without distance-based outlier pruning.

**Table S1.** Information of insect OBPs used to construct a maximum likelihood phylogenetic tree.

| Reference | Name | Accession # |
|---|---|---|
| Lu et al. 2025 [1] | TminOBP16 | — |
| | TyunOBP16 | — |
| | TbreOBP16 | — |
| | TbreOBP10 | — |
| | TminOBP10 | — |
| | TyunOBP10 | — |
| | TminOBP9 | — |
| | TyunOBP9 | — |
| | TbreOBP9 | — |
| Li et al. 2025 [2] | PantOBP8 | — |
| | PantOBP10 | — |
| | PantOBP12 | — |
| | PantOBP18 | — |
| | PantOBP19 | — |
| | PantOBP25 | — |
| | PantOBP38 | — |
| | PantOBP39 | — |
| Li et al. 2025 [3] | CaspOBP12 | — |
| Li et a. 2026 [4] | CaspOBP9 | — |
| Wang et al. 2024 [5] | TcOBPC12 | EEZ97740.1 |
| Liang et al. 2024 [6] | RhorOBP1 | — |
| Abendroth et al. 2025 [7] | LdecOBP33 | XP_023021253.2 |
| This study | LdecOBP36 | XP_023024287.2 |
| Yuan et al. 2024 [8] | AgerOBP23 | WXH72102.1 |
| Wang et al. 2024 [9] | PxylOBP3 | — |
| | PxylPBP2 | — |
| Bautista et al. 2015 [10] | PxylOBP13 | — |
| Zhang et al. 2020 [11] | AlepPBP2 | — |
| | AlepPBP3 | — |
| Zhang et al. 2020 [12] | AlepGOBP1 | — |
| | AlepGOBP2 | — |
| Huang et al. 2025 [13] | SlitGOBP2 | — |
| Li et al. 2025 [14] | AmelOBP14 | NP_001035313.1 |
| Qiu et al. 2023 [15] | AmelOBP17 | NP_001035297.1 |
| Li et al. 2023 [16] | MpulOBP6 | AQN78384.1 |

— indicates no accession number was found in public databases. These sequences that were not found in public databases were adapted from the indicated reference.

**Table S2.** Primers used in this study.

| Name | Sequence (5’ – 3’) | Purpose |
| --- | --- | --- |
| FullLdecOBP36F | ATGTTACATCAGTGCTCA | Full length sequencing |
| FullLdecOBP36R | TCAAATCAGGAACCAATTC | |
| qLdecOBP36F | GGCAGCTCTGAACAAATGCA | qRT-PCR |
| qLdecOBP36R | AGGAACCAATTCACAGGATCTGC | |
| qLdecOBP33-AF-1 | GCATCAGCATTGAAAACTGCAAAG | |
| qLdecOBP33-AR-1 | TGGTAAGAAGTAGTTCTCGGGATTATC | |
| qLdecRpl4F | AAAGAAACGAGCATTGCCCTTCCG | |
| qLdecRpl4R | TTGTCGCTGACACTGTAGGGTTGA | |
| qLdecEf1αF | AAGGTTCCTTCAAGTATGCGTGGG | |
| qLdecEf1αR | GCACAATCAGCTTGCGATGTACCA | |
| dLdecOBP36F | TAATACGACTCACTATAGGGCTACCATCGGAGCTACAAG | RNA interference |
| dLdecOBP36R | TAATACGACTCACTATAGGGTATCTCTGGATGCGCTGA | |
| dGFP-F | TAATACGACTCACTATAGGGCCATCTCCTTCAAGGACG | |
| dGFP-R | TAATACGACTCACTATAGGGCTCAGGTAGTGGTTGTCG | |
| LdOBP36del-F | GCGATTAAGCTGCCGA | Signal peptide deletion |
| LdOBP36del-R | CATATGTATATCTCCTTCTTAAAGTTAAAC | |
| LdOBP36-clone2-Frag-F | CTTCCAATCCATTAAGCTGCCGAGCGAGC | Creation of final expression vector |
| LdOBP36-clone2-Frag-R | GGATCCGTTAAATCAGAAACCAGTTAACCGGGT | |
| LdOBP36-pET1B-Vect-F | GTTTCTGATTTAACGGATCCGAATTCGAGCG | |
| LdOBP36-pET1B-Vect-R | GCAGCTTAATGGATTGGAAGTACAGGTTTTCATGG | |
